# BrMDP: A *Brassica rapa* Multi-omics Data Platform

**DOI:** 10.64898/2026.12.08.769408

**Authors:** Yuanming Liu, Yujie Gu, Qihang Yang, Zizhuo Han, Xiaocong Chang, Xinlong Wang, Mengran Yang, Haocheng Li, Jingyi Bai, Yongchao Su, Mengyang Liu, Yiguo Hong, Wei Ma, Jianjun Zhao

**Author notes:** Correspondence: Jianjun Zhao, Wei Ma. These authors contributed equally to this article (Yuanming Liu, Yujie Gu, Qihang Yang).

## Abstract

*Brassica rapa* is an economically important Brassicaceae vegetable and the A-genome ancestor of the U-triangle species. The rapid accumulation of telomere-to-telomere (T2T) genome assemblies, pangenomes, population-scale genomic variation, transcriptome datasets, and mutant resources for B. rapa underscores the need for an integrated platform for gene mining. We present BrMDP (http://www.brmdp.com), an integrated multi-omics knowledge platform for *B. rapa*. With a T2T pangenome as its backbone, BrMDP integrates 31 genome assemblies, genomic variants from 1,720 accessions, 59 transcriptome datasets, and 300 EMS mutant lines with remapped mutations and associated phenotypes. It further includes curated literature, gene families, and an AI-powered Genomic Agent for interactive exploration and analysis of the integrated data. BrMDP provides an accessible hub for Brassica genomics research and crop improvement.

## Maintext

The rapid accumulation of high-quality genomes, population-scale variation and functional genomics datasets has increased the need to integrate and systematically explore dispersed resources for trait dissection and candidate gene discovery. To address this challenge, *Brassica rapa* plays an indispensable role. It is not only an economically important Brassicaceae crop but also the foundational A-genome diploid in the Triangle of U, serving as the A-genome progenitor of *Brassica napus* and *Brassica juncea* (McAlvay et al., 2021). During its relatively short domestication history, *B. rapa* has diversified into multiple morphotypes, including Chinese cabbage, pak choi, caixin, oilseed and turnip, with marked differences in leafy heading, vernalization requirement, branching habit, seed yield and quality, and swollen root formation. In recent years, the successive release of representative *B. rapa* genome assemblies, T2T gapless genomes, pangenomic resources, population resequencing data, transcriptomes and mutant collections has made *B. rapa* one of the most extensively characterized species in Brassicaceae (Ma et al., 2026; Zhou et al., 2024; Zhang et al., 2023; Cai et al., 2021). Together, its diverse cultivated morphotypes and expanding data resources provide a basis for studying crop diversification and the genetic basis of agronomic traits, while also supporting the development of species-level databases for functional gene discovery.

Public resources such as BRAD, TBGR, PlantPan, Ensembl Plants, NCBI/GWH and CCEMD have provided important access points for *Brassica* and Brassicaceae genomics (Chen et al., 2022; Sun et al., 2022; Supplementary Table 1). The pressing need is therefore not only broader access to these resources, but a framework in which users can start from a candidate gene, genomic region or trait-associated locus and rapidly trace its annotation, natural variation, expression context and mutant evidence. At the interface level, researchers also need more intuitive ways to access data modules and analysis tools without repeated switches between menu-driven pages. To address this need, we developed BrMDP (http://www.brmdp.com), a species-specific, T2T pangenome-centered knowledge platform for *B. rapa* (Figure 1A and Supplementary Table 1). Built upon the gapless T2T-CCA03 genome as the primary reference framework, BrMDP organizes diverse genomic and functional resources, including representative genomes, natural population variants, EMS mutant resources with induced variants and associated phenotypes, expression profiles, curated publications and gene-family annotations, around genes and genomic regions, enabling users to start from a candidate gene or genomic region and trace its sequence, variation, expression and function-related information. To facilitate access to these resources, BrMDP includes Genomic Agent module as an auxiliary natural-language interface for selected data queries, tool calling and chart-based result interpretation. This design not only provides a practical platform for functional genomics research in *B. rapa* but also offers a transferable framework for building species-level multi-omics databases in other plant species with rapidly expanding pangenomic resources.

**Figure 1.**
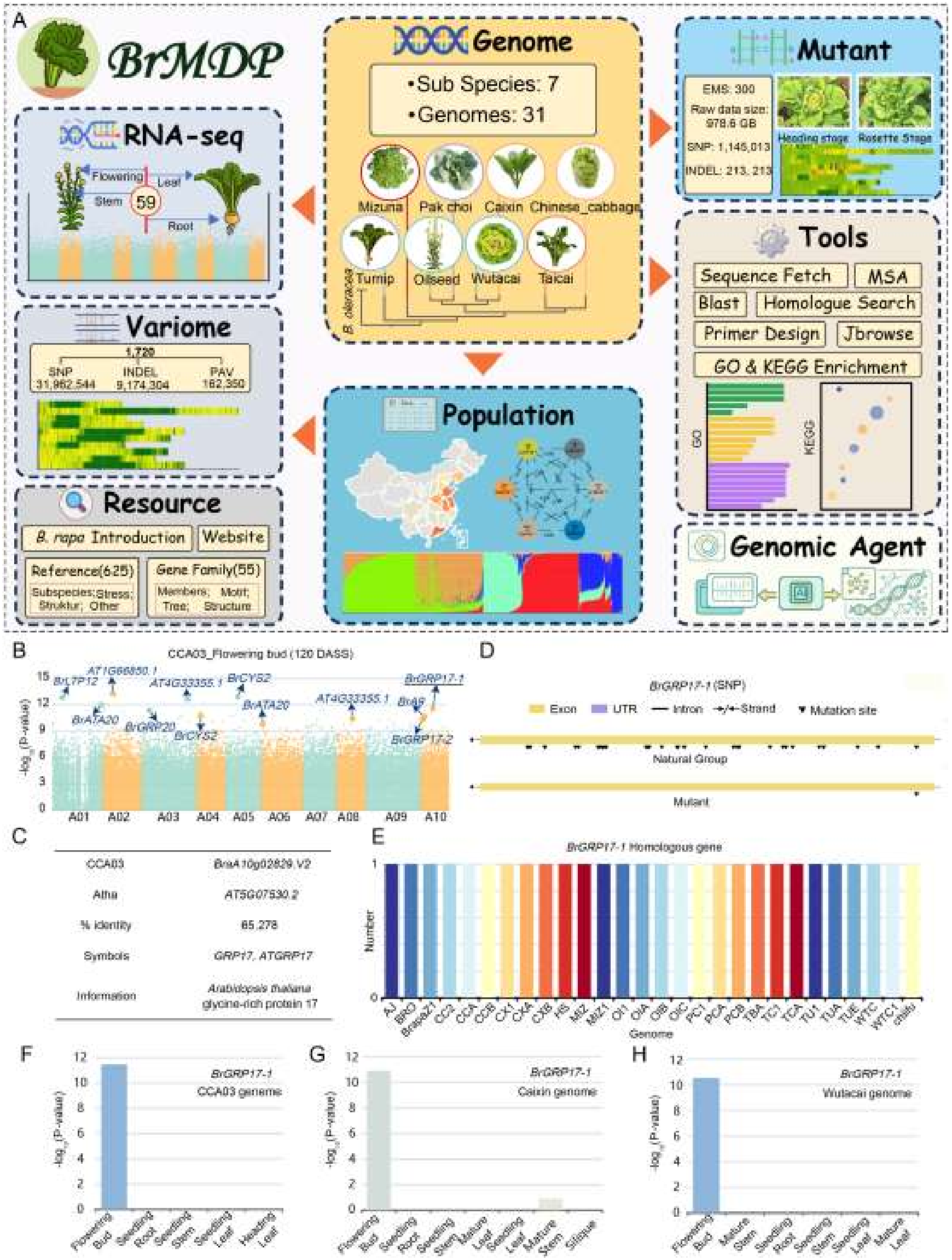
Overview of BrMDP and an example of flowering-related candidate gene exploration. **(A)** Modular structure of BrMDP. **(B)** Genome-wide distribution of flower bud-preferentially expressed genes in CCA03. Genes underlined are used for subsequent analysis. **(C)** Homology information of *BrGRP17-1* and *Arabidopsis AtGRP17*. **(D)** SNP distribution of *BrGRP17-1* in natural germplasms and EMS mutants. **(E)** Statistics of *BrGRP17-1* homologous genes across 31 *B. rapa* genomes. **(F-H)** Tissue expression patterns of *BrGRP17-1* in CCA03, Caixin and Wutacai genomes.

### DATA RESOURCES IN BrMDP

BrMDP contains six resource modules: Genome, Population, Variome, Mutant, Transcriptome and Resource. These modules provide access to representative genome assemblies, population-scale resequencing data, genome-wide variants, EMS mutant resources, expression profiles, curated publications and pre-analyzed gene families. The resources are organized using unified gene identifiers and standardized functional annotations, providing a consistent framework for browsing, retrieval and comparison across diverse data types.

The Genome module includes 31 high-quality *B. rapa* genome assemblies covering major cultivated subspecies and morphotypes, including Chinese cabbage, pak choi, caixin, wutacai, mizuna, taicai, oilseed and turnip (Ma et al., 2026; Zhou et al., 2024; Zhang et al., 2023; Cai et al., 2021; Supplementary Table 2). For each independently annotated genome assembly, BrMDP provides genome sequences, transcript sequences, coding sequences and protein sequences, together with publication sources and assembly statistics. Homology-Search tool enables users to identify homologous genes between each assembly and the T2T-CCA03 reference, with corresponding gene mappings available for download. Functional annotations, including GO terms, KEGG pathways, Pfam domains and transcription factor predictions, are organized in the Genome Annotation submodule.

The Population and Variome modules provide population-scale genetic resources based on 1,720 globally representative *B. rapa* accessions, with an average sequencing depth of 26.1×. The Population module records accession information, geographic origin, germplasm type and sequencing quality metrics, and provides population structure, phylogenetic relationships, principal component analysis and selection-related statistics. Using T2T-CCA03 as the reference, the Variome module contains 31,962,544 SNPs, 9,174,304 InDels and 162,350 PAVs identified from these accessions.

The Mutant module focuses on EMS-induced mutant resources of Chinese cabbage. By re-mapping resequencing data to the T2T-CCA03 reference genome, this module provides updated mutation localization and functional annotation. Users can retrieve mutation positions, variant types, predicted effects and corresponding mutant lines, together with phenotypic images from rosette and heading stages.

The Transcriptome module includes both in-house expression datasets and published public RNA-seq resources. The in-house expression atlas covers major cultivated morphotypes, multiple tissues and key developmental stages (Supplementary Table 3). BrMDP also curates 320 published *B. rapa* RNA-seq datasets and classifies them by research topic, morphotype, tissue type and developmental context.

The Resource module provides curated publications, links to relevant *Brassica* and plant genomics databases, and 55 pre-analyzed gene families based on the T2T-CCA03 reference genome. The gene-family resource summarizes member composition, phylogenetic relationships, conserved motifs and gene structures, providing a useful starting point for studies of gene family evolution and functional diversification in *B. rapa*.

### RESOURCE EXPLORATION, ONLINE TOOLS AND AI-ASSISTED INTERACTION

BrMDP supports a gene- and region-centered exploration workflow. Users can start from a gene ID, genomic region or functional keyword and access a unified genome annotation page, from which related entries in the Variome, Transcriptome and Mutant modules can be reached directly. This design enables users to examine a target locus across multiple evidence layers within the same platform.

Module-specific views further support visualization and comparison of different data types. The Variome module allows SNPs, InDels and PAVs to be filtered by position, gene ID and variant type, together with variant annotation and genotype distribution. The Transcriptome module displays expression profiles across tissues, developmental stages and cultivated morphotypes, and supports comparisons among selected samples or groups. The Mutant module links EMS-induced mutation sites with predicted functional effects and phenotypic images, allowing users to inspect induced variants together with corresponding visible traits.

The standalone Tools module supports sequence fetch, homology search, multiple sequence alignment, primer design, GO and KEGG enrichment analysis, and genome browsing through JBrowse. Built on BrMDP-indexed datasets, these tools allow users to perform routine sequence analysis, functional annotation and genomic-context inspection directly within the platform.

As an additional AI-assisted interaction layer, Genomic Agent, powered by DeepSeek’s deepseek-v4-pro model, provides a natural-language entry point for selected BrMDP resources and tools. Users can retrieve gene annotations, expression profiles, variation information, homologous genes and FASTA sequences, or call functions such as GO enrichment, multiple sequence alignment, primer design and BLAST. It also supports chart-based result display and interpretation of retrieved results, offering a complementary route for accessing BrMDP through natural-language interaction.

### CASE STUDY: GENE-CENTERED EXPLORATION OF *BrGRP17*

To demonstrate the utility of BrMDP’s database-driven mining pipeline, we performed a workflow to screen candidate genes potentially associated with reproductive development. By querying the tissue expression atlas in the Transcriptome module, we screened 12 candidate genes preferentially expressed in flower buds relative to vegetative tissues (Supplemental Table 4), including two paralogous copies of *GRP17* (*BrGRP17-1* and *BrGRP17-2*) (Figure 1B and Supplemental Figure 1). Using the built-in Homologue Search tool, we identified *BrGRP17-1* as the putative ortholog of the *Arabidopsis* gene *AtGRP17*, which has been reported to be involved in pollen development and fertility-related processes (Mayfield and Preuss, 2000; Lu et al., 2020; Figure 1C).

Next, we explored the pan-genomic distribution of *BrGRP17-1* across the 31 assemblies, revealing its presence in 28 genomes alongside distinct deletion variations (Figure 1D-E and Supplemental Table 5). Natural SNPs and EMS-induced mutations in *BrGRP17-1* were then examined using the Variome and Mutant modules (Supplemental Figure 2; Supplemental Table 5 and 6). An independent mutant line, S156, harbors a homozygous candidate mutation in *BrGRP17-1*(Supplemental Figure 3). Spatiotemporal expression profiling revealed a flower-bud-preferential expression across different accessions (Figure 1F-H, Supplemental Figure 4). These findings provide a basis for further functional validation of *BrGRP17-1*, while whether the identified coding variants contribute to flowering regulation in *B. rapa* remains to be established. This example illustrates how BrMDP links expression screening, homolog identification, pangenomic distribution and variant exploration within a gene-centered workflow. The same candidate-gene query can also be initiated through BrMDP Genomic Agent (Supplemental Figure 5), providing a natural-language route to retrieve linked annotation, expression, variation and sequence information for rapid inspection.

In summary, BrMDP provides a species-specific, T2T pangenome-centered knowledge platform for *B. rapa* that organizes diverse genomic and functional resources around genes and genomic regions. By enabling users to trace sequence features, natural variation, expression patterns and functional information from candidate loci within a unified environment, BrMDP supports trait dissection, candidate gene prioritization and functional research. Furthermore, BrMDP provides a transferable framework for developing species-level multi-omics databases in other plants with expanding pangenomic resources by combining standardized resource organization with more accessible data exploration approaches, including AI-assisted natural-language interaction.

## DATA AND CODE AVAILABILITY

Genome assemblies and raw sequencing data reported in Ma et al. (2026) are available from NCBI under BioProject PRJNA1297980. Processed datasets, including genome annotations, functional annotations, variation records, expression profiles and mutant resources, are freely accessible and downloadable through BrMDP (http://www.brmdp.com) without user registration. The source code of the BrMDP platform and the associated data-processing scripts are deposited in Zenodo (https://doi.org/10.5281/zenodo.24311286).

## ACKNOWLEDGMENTS

The authors declare no competing interests.

## AUTHOR CONTRIBUTIONS

J.Z. and W.M. directed the project and revised the manuscript. Y.L. and Y.G. conceived the study and wrote the manuscript. Y.H. and M.L. revised the final version of the manuscript. Y.L. and Y.G. performed the bioinformatics analyses. Q.Y., Z.H., X.C., X.W. and M.Y. constructed the BrMDP database and functional modules. Y.L., Y.G., Q.Y., Z.H., X.C., X.W., M.Y., H.L., Y.S. and J.B. organized multi-omics data. manually curated gene annotation information, and tested the functionality of BrMDP. All authors read and approved the final manuscript.

## SUPPLEMENTAL INFORMATION

Supplemental information is available online.

