## Supplementary Files for "BrMDP: A *Brassica rapa* Multi-omics Data Platform"

**Affiliations**
^1^State Key Laboratory of North China Crop Improvement and Regulation, International Joint Laboratory for Molecular Breeding of Vegetables, Key Laboratory of Vegetable Germplasm Innovation and Utilization of Hebei, College of Horticulture, Hebei Agricultural University, Baoding, Hebei, China

^2^These authors contributed equally to this article.
***Correspondence:**
Jianjun Zhao (jjz1971@aliyun.com), Wei Ma (mawei0720@163.com)

**Contents**

**Supplemental Figure 1** Expression heatmap of 12 candidate genes across five different tissues in *Brassica rapa* CCA03.

**Supplemental Figure 2** Distribution of mutation sites of *BrGRP17-1* in natural group and mutant lines.

**Supplemental Figure 3** Representative rosette and heading-stage phenotypes of S156, an EMS mutant line harbouring a homozygous mutation in *BrGRP17-1*.

**Supplemental Figure 4** Tissue-specific expression profiles of *BrGRP17-1* across five *Brassica rapa* accessions: (A) Chinese cabbage (CC2), (B) pak choi (PC1), (C) taicai (TC1), (D) oilseed (OI1) and (E) mizuna (MIZ1).

**Supplemental Figure 5** Web interface for the retrieval and comprehensive information query of *BrGRP17-1.*

**Supplemental Figure 6** Extended detailed characterization outputs derived from the same *BrGRP17-1* query session.

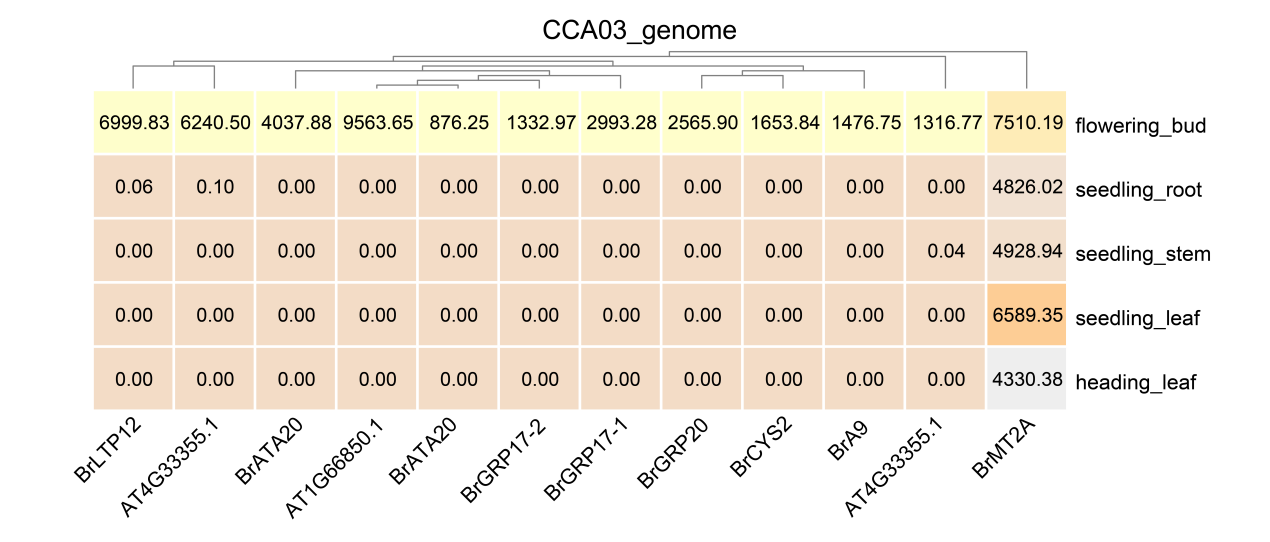

**Supplemental Figure 1** Expression heatmap of 12 candidate genes across five different tissues in *Brassica rapa* CCA03.

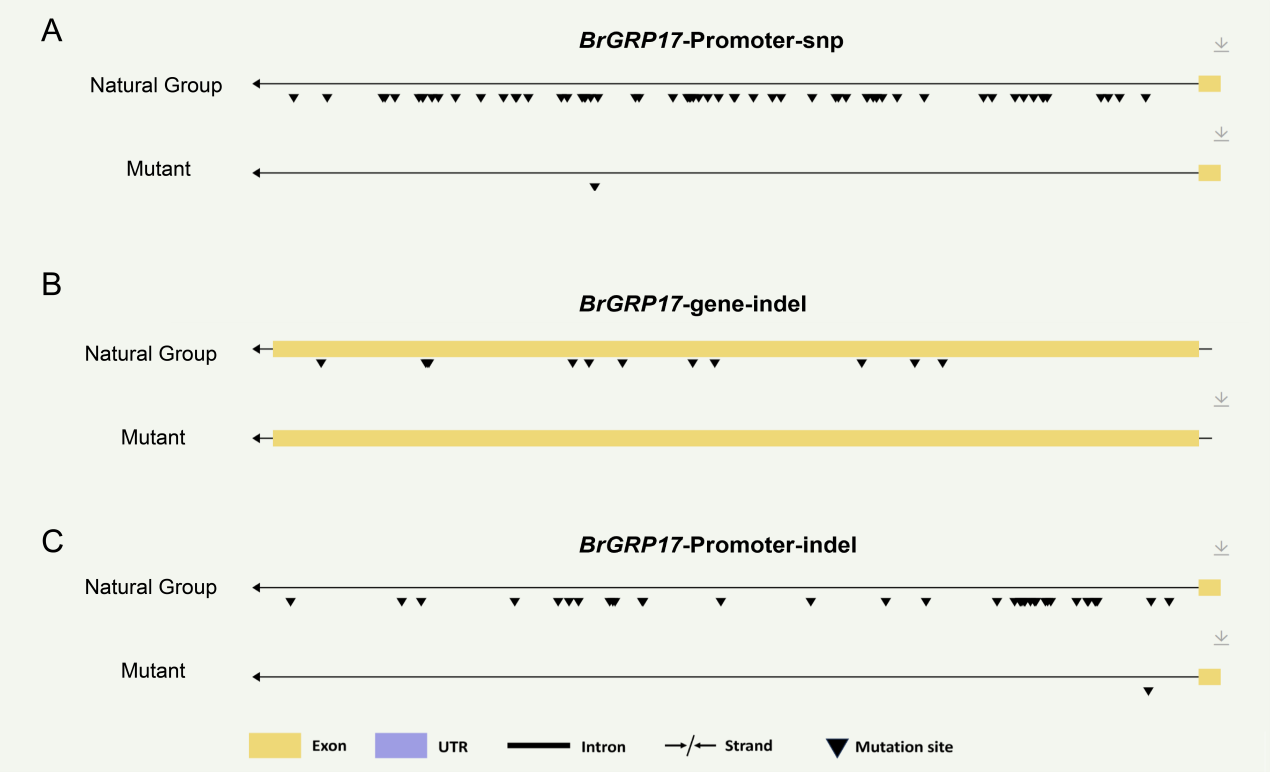

**Supplemental Figure 2** Distribution of mutation sites of *BrGRP17-1* in natural group and mutant lines.

(A) Distribution of SNP variants within the 2000 bp upstream promoter region of *BrGRP17-1*. (B) Distribution of insertion/deletion (InDel) variants in the gene body of *BrGRP17-1*. (C) Distribution of insertion/deletion (InDel) variants within the 2000 bp upstream promoter region of *BrGRP17-1*. Natural Group represents natural cabbage germplasm populations, while Mutant indicates EMS-induced mutant lines.

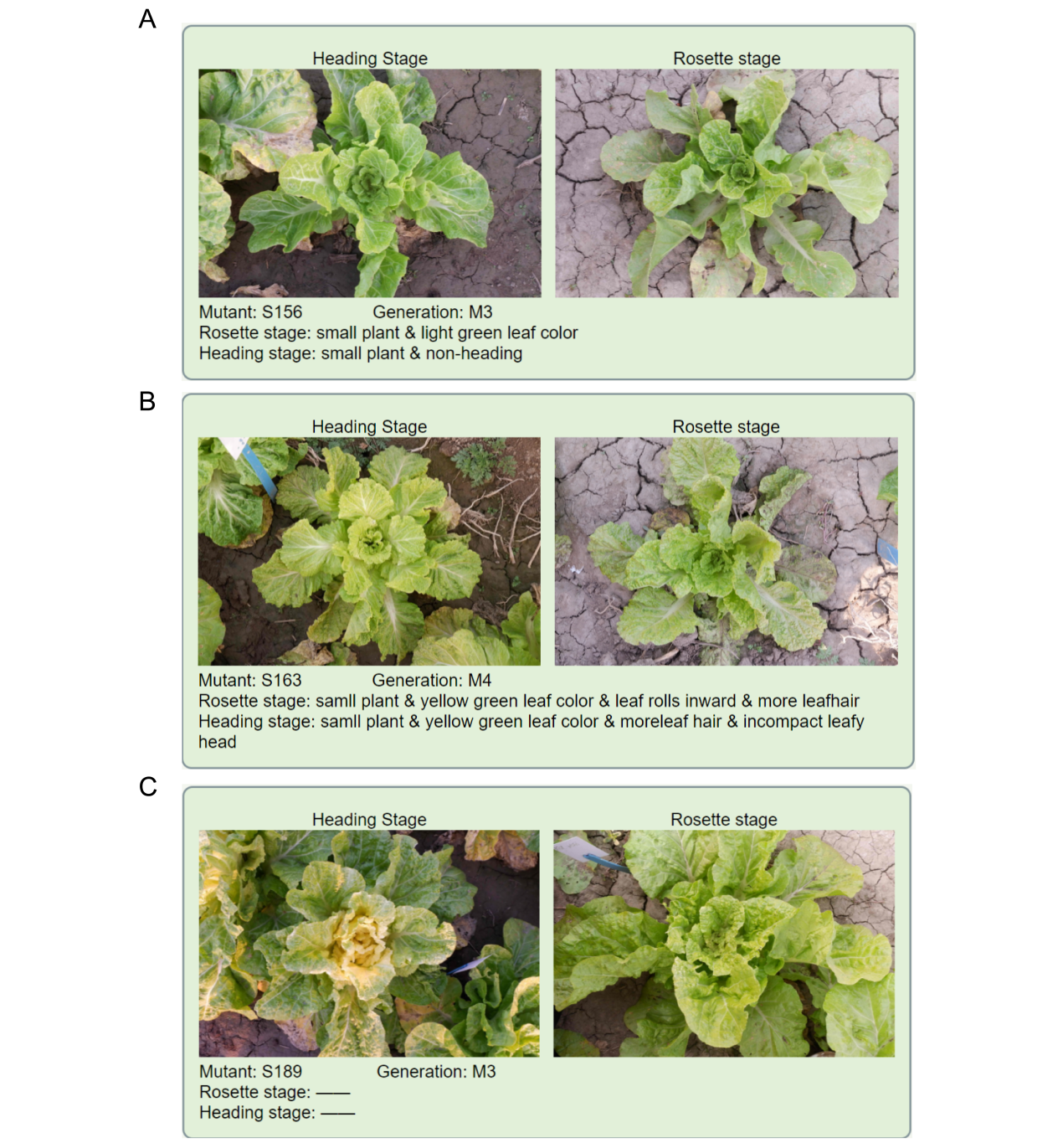

**Supplemental Figure 3** Representative rosette and heading-stage phenotypes of S156, an EMS mutant line harbouring a homozygous mutation in *BrGRP17-1*.

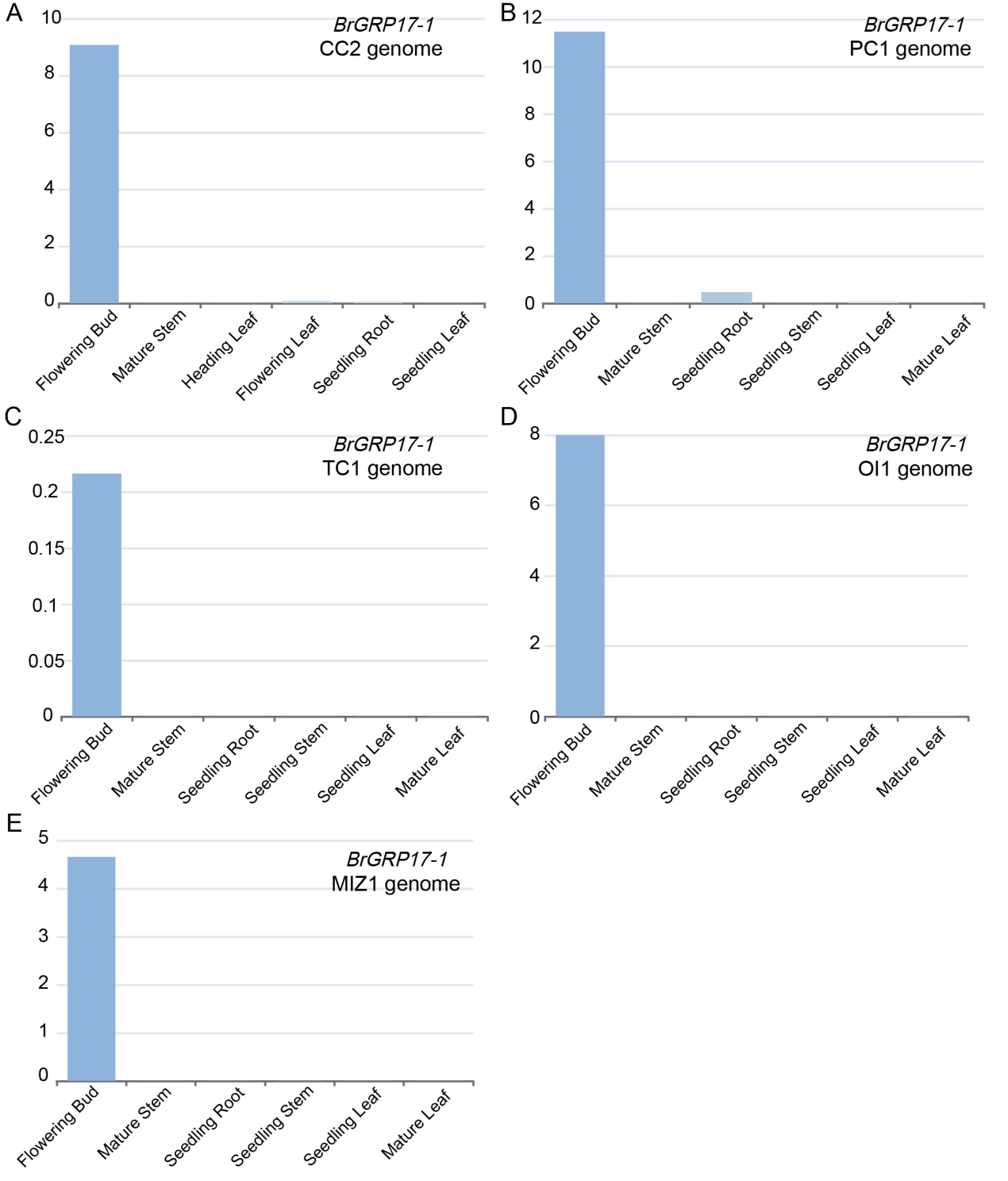

**Supplemental Figure 4** Tissue-specific expression profiles of *BrGRP17-1* across five *Brassica rapa* accessions: (A) Chinese cabbage (CC2), (B) pak choi (PC1), (C) taicai (TC1), (D) oilseed (OI1) and (E) mizuna (MIZ1).

Relative expression levels were detected in flowering bud, mature stem, heading leaf, flowering leaf, seedling root, seedling stem, seedling leaf, and mature

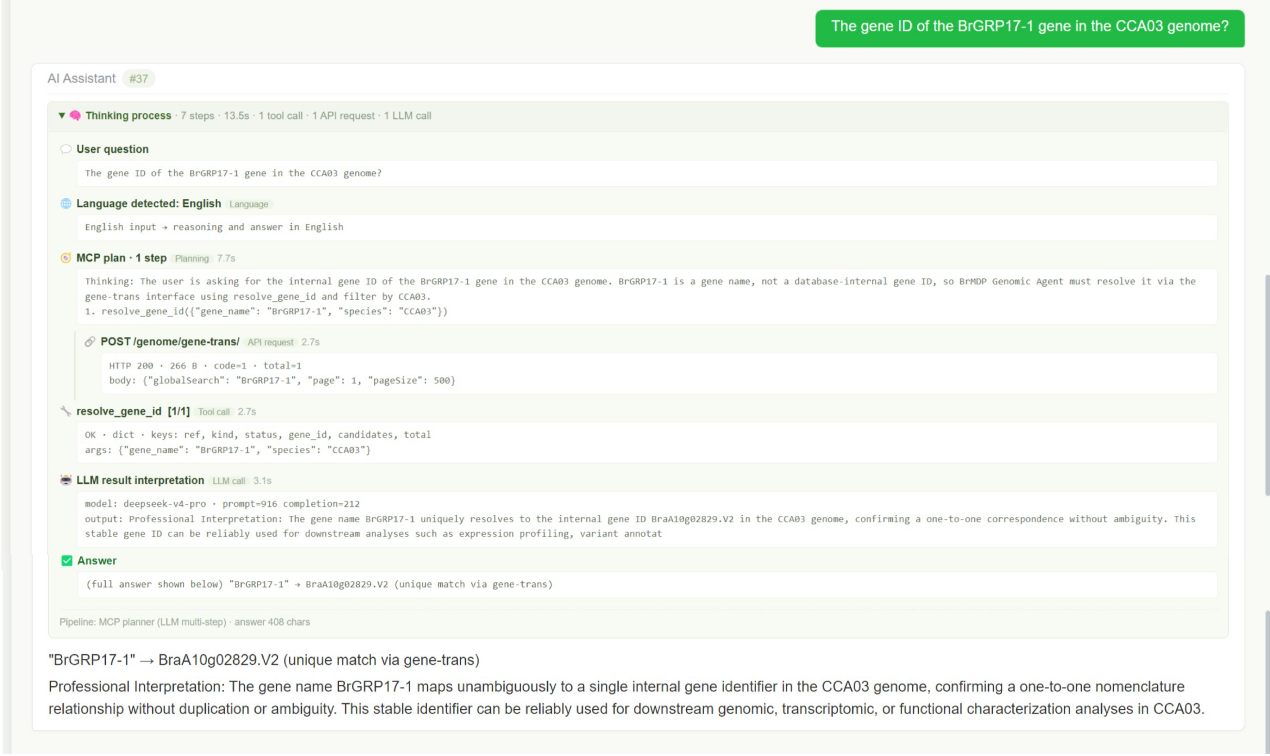

**Supplemental Figure 5** Query session for *BrGRP17-1*. This panel displays the full workflow of this genomic inquiry, including the user input asking for gene functions of *BrGRP17-1* in the CCA03 genome, the intermediate tool API calls executed for gene ID resolution and functional annotation retrieval, and the final answer with gene functional interpretation. Only partial content of the web interface is shown
